# Fragment mapping reveals orthosteric and cryptic targeting opportunities of Enterovirus A71 2A protease

**DOI:** 10.64898/2026.12.29.777341

**Authors:** Xiaomin Ni, Michael Fairhead, Siyi Wang, Nathan Wright, Ryan M Lithgo, Jenke Scheen, Ben Emery, Ronald Cvek, Ashley C.W. Pike, Peter G Marples, Blake H Balcomb, Jasmin Cara Aschenbrenner, Nathaniel T. Kenton, Marcus E. Farmer, Eleanor P Williams, Warren Thompson, Daren Fearon, Lizbé Koekemoer, Alpha A. Lee, Annette von Delft, Karla Kirkegaard, Frank von Delft

## Abstract

The Enterovirus A71 (EV-A71) 2A protease is a multifunctional viral enzyme that mediates its own release from the N-terminal capsid protein VP1 through intramolecular cleavage and subsequently cleaves host proteins normally involved in translation, innate immune responses and other cellular processes. Despite its promise as an antiviral target for multiple enteroviruses, 2A protease inhibitor development remains limited, with reported inhibitors largely restricted to substrate-based designs and repurposed covalent protease inhibitors. To comprehensively explore targeting opportunities of 2A protease, we determined crystal structures that capture the conformational states before and after its self-cleavage and identified conformational rearrangements associated with VP1-2A cleavage. Comparative analysis of crystallographic fragment screens against both states reveals orthosteric and cryptic targeting opportunities in 2A protease. Substrate-referenced fragment mapping identified an anchoring position for orthosteric inhibitor development, whereas fragment screening against the immature state identified a cryptic pocket adjacent to the cleavage site. This cryptic pocket can potentially modulate 2A enzymatic activity by reorienting the scissile carbonyl at the substrate cleavage site. Moreover, the cryptic pocket overlaps with the binding interface of host methyltransferase SETD3, suggesting that targeting this single cryptic site could potentially modulate both enzymatic activity and host factor interaction. Together, these findings expand the targeting opportunities for 2A protease and provide a structural framework for developing both orthosteric and cryptic antiviral strategies.

## Introduction

The Enterovirus A71 (EV-A71) 2A protease is a multifunctional viral cysteine protease, containing a catalytic triad of His21, Asp39 and Cys110. The first reaction catalysed by 2A is its intra-molecular release from viral capsid protein VP1 during viral polyprotein processing^1,2^. The self-cleavage of the VP1-2A precursor is critical for subsequent processing events by the mature 2A protein and for capsid maturation^2^. 2A protease also cleaves multiple host proteins. In particular, 2A cleaves host translation initiation factor eIF4G to facilitate viral translation^3^. It also directly binds to the host methyltransferase SETD3, an essential factor for enterovirus replication, with low-nanomolar binding affinity^4, 5^. SETD3 is required for growth of enteroviruses and 2A-SETD3 complexes have been structurally characterized^4, 5^. These multiple functions of 2A protease should enable the development of compounds that not only block viral polyprotein and host protein cleavage but potentially SETD3 recruitment and utilization as well.

Despite considerable structural characterization of Enterovirus 2A proteases and the presence of a well-defined substrate-binding cleft, EV-A71 2A remains substantially underdeveloped as an antiviral drug target. Most reported inhibitors are limited to substrate-derived peptides or pseudo-substrates with modest potency^3^. The successful repurposing of hepatitis C virus inhibitor telaprevir extends only to the 2A protease of Enterovirus D68^6^. For EV-A71, only a limited number of non-peptidic inhibitors have been reported, including CW-33, which showed moderate biochemical inhibition of 2A and antiviral activity^7^, and the more recently identified etoposide, exhibiting low-micromolar cellular antiviral activity^8^. However, none of these small molecules has experimental structures available to facilitate compound optimization.

Emerging evidence suggests that targeting intramolecular cleavage may provide an alternative antiviral strategy^9, 10^. Inhibition of the cleavage between capsid protein VP1 and 2A protease leads to the accumulation of VP1-2A precursors, which are known to be dominant inhibitors of viral growth^11, 12^. There are 60 copies of VP1 in each viral capsid and the observed genetic dominance of uncleaved precursors is consistent with the sub-stoichiometric inhibition observed in other examples of capsid protein modulation, such as Lenacapavir and Pocapavir^11, 13, 14^. Nevertheless, targeting intramolecular cleavage is intrinsically challenging due to the rapid autocatalytic processing of the covalently linked protease and its substrate, creating substantial barriers to competitive inhibition. Better structural understanding of the intramolecular cleavage state is therefore needed to identify targeting opportunities for exploiting this mechanism therapeutically.

Here we determined crystal structures that capture the conformational states of 2A protease before and after its self-cleavage and identified conformational rearrangements associated with VP1-2A cleavage. Crystallographic fragment screening against both states of 2A was performed to map the targeting opportunities for small-molecule inhibitor development. This study revealed binding hotspots within the canonical active site pocket and identified a cryptic pocket adjacent to both the cleavage site and the conserved Zn-binding site, providing new opportunities for structure-guided antiviral development.

## Results

### Structures of immature and mature 2A protease capture conformational states before and after self-cleavage

To study the 2A protease prior to self-cleavage, we designed an inactive construct that contains its natural substrate, ‘ITTL’, from the C-terminal residues of capsid protein VP1 (Figure 1A). The catalytic cysteine residue (Cys110) was mutated to alanine to prevent self-cleavage and mimic the precursor state. Hereafter, this protein is referred to as the 2A precursor. This construct yielded stable protein and reproducibly produced crystals diffracting to 1.5 Å on average. Our high-resolution crystal structure (PDB ID: 9FGO) revealed that the VP1-2A junction residues fully occupy the active site, exhibiting good shape complementarity with the 2A binding cleft (Figure 1A). No other binding pocket was observed in the 2A precursor crystal structure.

**Figure 1.**
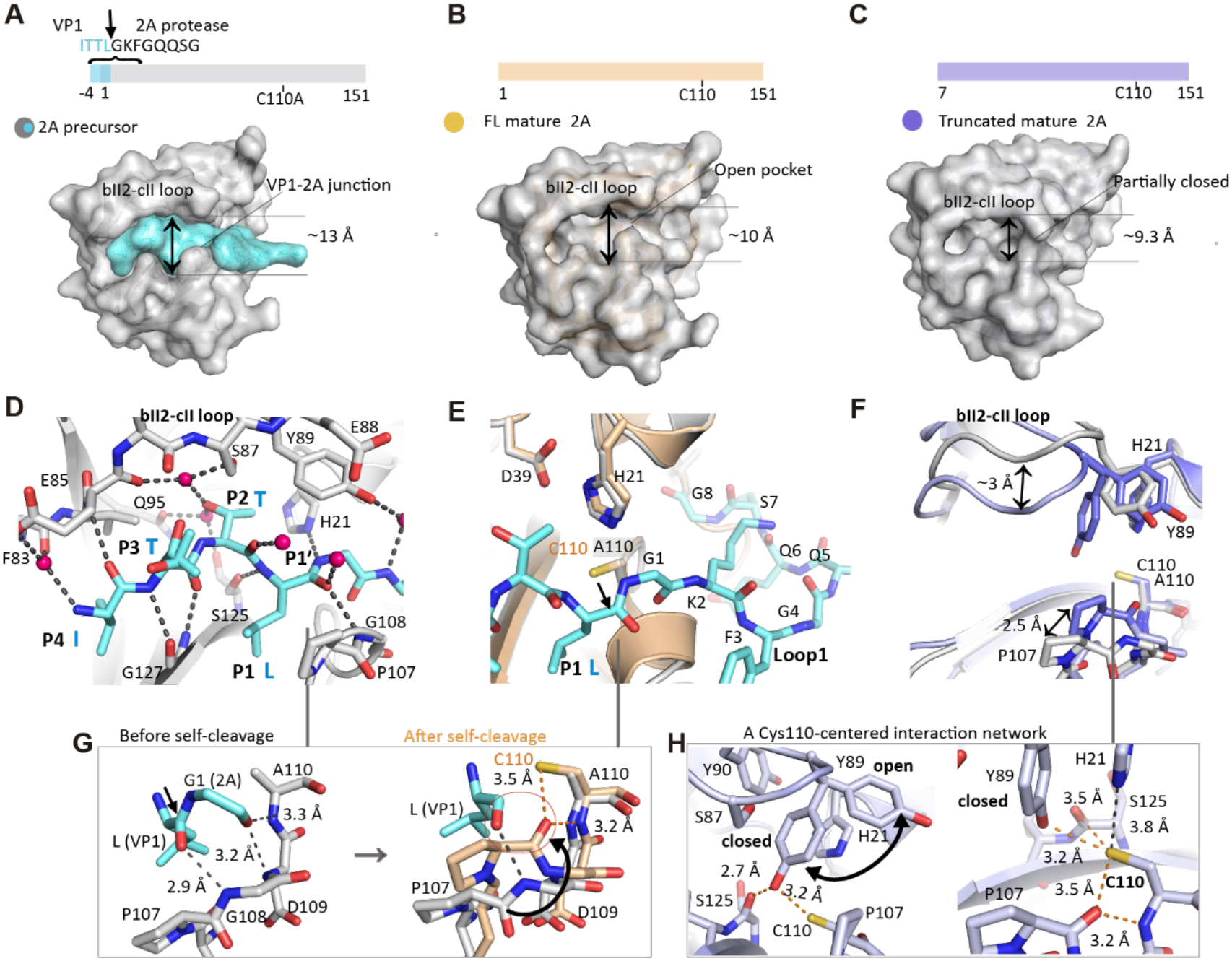
Structures of immature and mature 2A protease capture conformational states before and after self-cleavage. (A) Surface view of 2A precursor structure showing the pocket occupied by the VP1-2A junction (coloured in cyan). PDB ID: 9FGO. Its catalytic residue Cys110 was mutated to alanine to inactivate the proteolytic activity. Surface view of mature 2A with an open elongated binding cleft (B) and a partially closed binding cleft (C) regulated by bII2-cII loop. (D) The natural substrate forms an extensive H-bond network in the active site. (E) Structural alignment of 2A precursor and full-length mature 2A protease (coloured in wheat, PDB ID: 4MG3). The catalytic residues are shown in sticks and aligned. The Loop1 observed in the 2A precursor structure is coloured in cyan. (F) Tyr89 adopts alternative conformations in mature 2A structure 8POA, protruding into and narrowing binding cleft in the partially closed state. 2A precursor and mature 2A are coloured in grey and blue, respectively. (G) The backbone flip of Pro107 and its associated hydrogen bonds observed before (left) and after self-cleavage (right). (H) Catalytic residue Cys110 participates in a hydrogen-bonding network within the binding cleft.

The 2A precursor structure captures the natural substrate, ‘ITTL’ of VP1, accommodated in the 2A active site with an extensive hydrogen-bonding network (Figure 1D) and also resolves the intact first eight N-terminal residues of 2A, Gly1-Gly8 (Figure 1E), which form a loop connecting the VP1 segment to the first β-strand of 2A protease. This loop is hereafter referred to as Loop1. The capsid residue isoleucine in the P4 position forms hydrogen bonds with the backbones of Phe83 and Glu85, while the P3 threonine residue forms two hydrogen bonds with the backbone of Gly127 (Figure 1D). The P2 threonine residue is stabilized by water-mediated hydrogen bonds with residues of Glu85, Ser87, Gln95 and Ser125. Its backbone forms another hydrogen bond with a solvent water. At the P1 position, the leucine side chain protrudes into a hydrophobic cavity formed by 2A Pro107 and the backbone of eII β-strand. Its backbone further forms two hydrogen bonds with Ser125 and Gly108 (Figure 1D, G).

To obtain the mature 2A structure after its self-cleavage, the full-length catalytically active EV-A71 2A protease construct was generated, but it did not yield crystals. As no structures of active EV-A71 2A protease were available in PDB at the time of this study, we used the structures of active Coxsackievirus A16 (CV-A16) 2A protease (PDB ID: 4MG3 and 8POA) to represent the mature state for comparative analysis. CV-A16 2A has only five residues that differ from EV-A71 2A sequence, which are distal to the active site.

Despite mutating the catalytic cysteine residue to alanine in the 2A precursor structure, the catalytic triad geometry is well aligned to that of the mature 2A protease (Figure 1E). Nevertheless, significant differences in local conformation, and therefore associated interactions, were observed between the immature and mature states. First, the backbone of Pro107, which is close to the cleavage site, was observed to flip its orientation between immature and mature state (Figure 1G). With the natural substrate bound in the active site, the backbone amide of Pro107 is oriented towards solvent. In this conformation, the scissile carbonyl oxygen at the substrate cleavage site forms a 2.9 Å hydrogen bond with the backbone of Gly108, and the substrate residue Gly1 of 2A at the P1’ position forms two weak hydrogen bonds with the backbones of Asp109 and Ala110 (the catalytic Cys110Ala mutation) (Figure 1G, left). In contrast, in the mature state, the Pro107 backbone amide flips towards Cys110, forming two hydrogen bonds with the side chain and backbone of Cys110. This conformation is incompatible with the accommodation of the VP1 residue leucine at the P1 position and 2A residue Gly1 at the P1’ position (Figure 1G, right).

Another significant conformational difference occurs in the ligand-recognition bII2-cII loop, which has been proposed to modulate the accessibility of the binding cleft^15^. In the 2A precursor structure, the side chain of Tyr89 within this loop is displaced away from the binding cleft, enabling the accommodation of the natural substrate within the active site (Figure 1D). In contrast, mature 2A exhibits both open and partially closed binding cleft as observed in structures 4MG3 (Figure 1B) and 8POA (Figure 1C), respectively. Compared with the precursor structure, the side chain of Tyr89 in the partially closed mature structure reorients towards Cys110, accompanied by a backbone mobility of approximately 3 Å of the ligand-recognition loop, resulting a narrower binding cleft (Figure 1C, F).

The alternative conformation of Tyr89 is accompanied with a distinct interaction network. Its hydroxyl group forms two hydrogen bonds with Ser125 and Cys110, and its aromatic ring is sandwiched between the side chains of Ser87 and His21(Figure 1H, left). Tyr89 is further stabilized by the hydrophobic interactions with surrounding residues Tyr90 and Pro107. Notably, in the partially closed binding cleft, the catalytic residue Cys110 participates in a hydrogen-bonding network involving the reoriented the side chain of Tyr89 and backbones of Pro107 and Ser125 (Figure 1H), suggesting a potential role of the catalytic residue Cys110 in coordinating Tyr89-associated conformational rearrangements within the active site.

### Fragment mapping reveals the ligandability of 2A protease

To comprehensively explore targeting opportunities in 2A protease, a crystallographic fragment screening of 1170 fragments was performed against the 2A precursor. Together with our previous crystallographic fragment screen against the mature 2A protease (PDB ID: 8POA)^16^, we have two sets of fragment screens across different states of 2A protease for comparative analysis (Figure 2).

**Figure 2.**
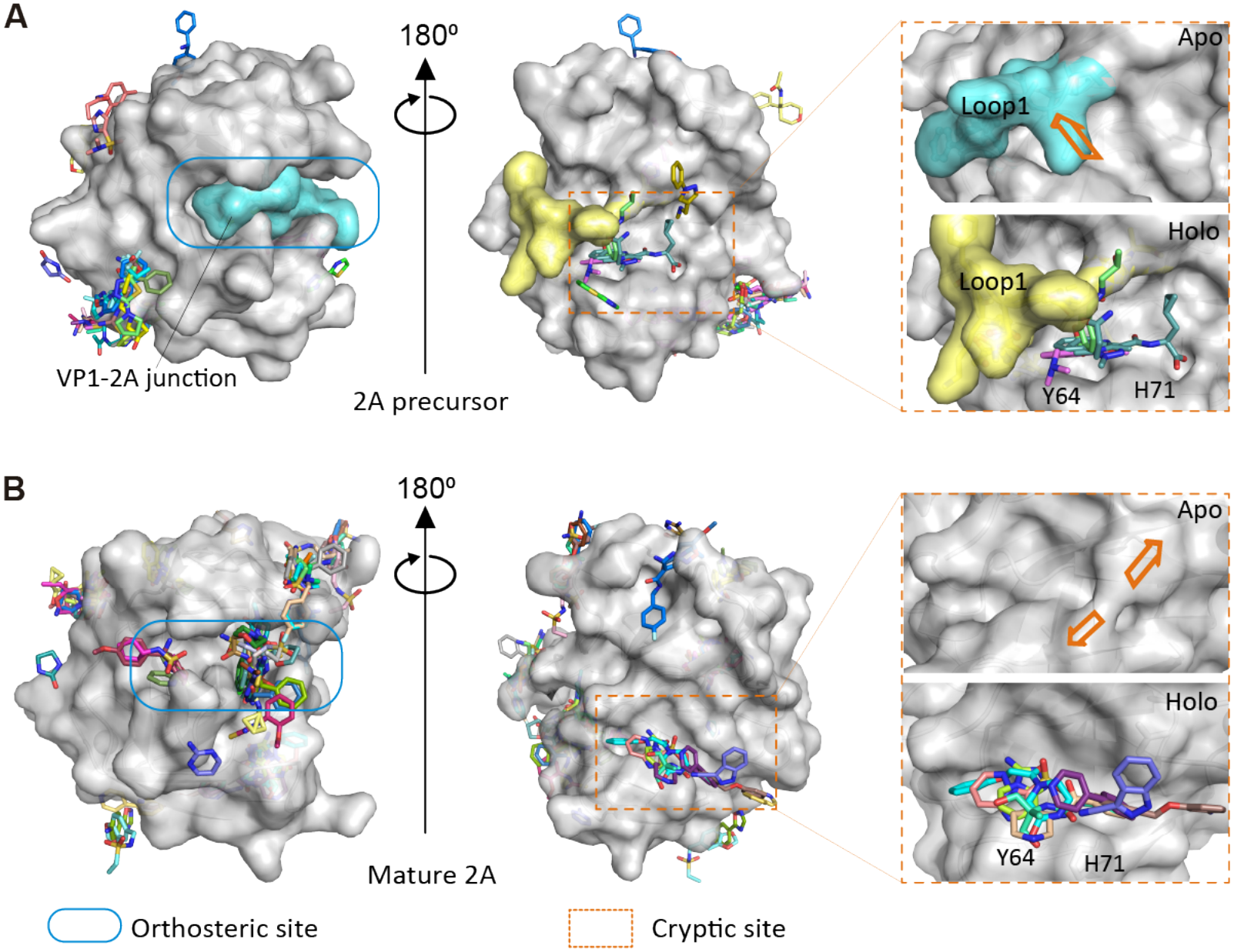
Fragment mapping reveals the ligandability of 2A protease. (A) Fragment hits on the surface of 2A precursor. The 2A protease protein surface is coloured in grey. The VP1-2A junction occupies the active site. It was coloured in cyan in the apo state and in yellow for fragment-bound state. Fragments are shown as sticks. A newly opened binding region is highlighted in a dashed box. Four fragments are shown as sticks bound in the new pocket. (B) Fragment hits on the mature 2A protease in the same orientation as 2A precursor. Most fragments cluster in the orthosteric site, which is highlighted by a blue cycle. Eight fragments were observed in the same region as appeared in the 2A precursor.

With the natural substrate occupying the active site, most fragment binders observed in the 2A precursor were attached to the protein surface, or bound to the protein-protein interface induced by crystal packing (Figure 2A, Supplementary Figure 1A). These fragment binders were considered crystallographic artefacts, as the crystallographic protein-protein interface is unlikely to be biologically relevant. However, four fragments were observed to bind in a newly opened pocket adjacent to the active site that was exposed by the Loop1 rearrangement (Figure 2A). Although the Loop1 is truncated in the mature 2A construct, eight additional fragments were observed to bind the mature 2A protease in the same region as those four fragments observed in the 2A precursor (Figure 2B). Together, the spatial overlap of these 12 fragment-binding poses suggests a potential cryptic pocket in 2A protease.

### Substrate-referenced fragment mapping reveals orthosteric targeting opportunities

Structural superposition of fragment poses within the orthosteric site with the natural substrate revealed several interaction features that could be exploited for orthosteric inhibitor development. First, the P2-P1 region was identified as a binding hotspot, where the majority of fragments cluster (Figure 3A). A recurrent aromatic feature was observed among fragments at the P1 position^16^, recapitulating the hydrophobic interaction of VP1 residue leucine at the P1 position. Second, additional chemical space and interactions were exploited for fragment binding at the P2 position, as exemplified by fragment Z32279730-bound structure **x0926** (PDB ID:7HOH) (Figure 3B). In the 2A precursor structure, the side chain of P2 threonine forms two water-mediated hydrogen bonds with side chains of Gln95 and Ser125 (Figure 3B). In contrast, the amide moiety of Z32279730 occupies the space of the bridging water molecule, forming direct hydrogen bonds with Gln95 and Ser125. An additional water-mediated hydrogen bond is formed with side chain of Arg93 (Figure 3B). Despite only occupying the P2-P1 position, **x0926** resembled the conformation as the natural substrate binding, including the backbone flip of Pro107 and backbone mobility of the ligand-recognition bII2-cII loop (Figure 3B, left). Together, these observations highlight the P2-P1 region as an anchoring site for ligand binding.

**Figure 3.**
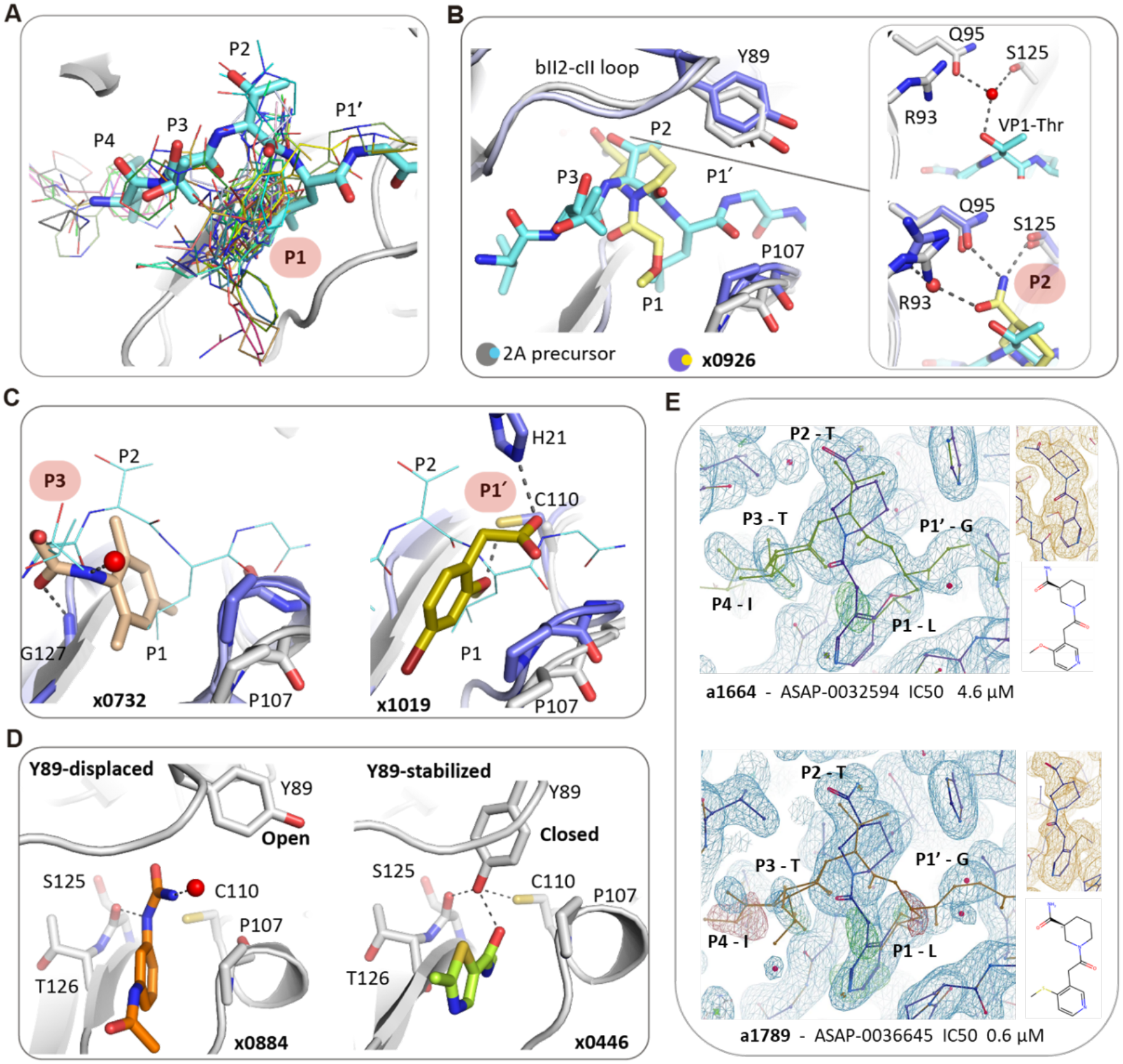
Substrate-referenced fragment mapping reveals orthosteric targeting opportunities in 2A protease. (A) Fragments cluster in the P2-P1 region. The natural substrate and fragments are shown in sticks and lines, respectively. (B) Additional chemical space and interactions observed at the P2 position. Fragment Z32279730 occupies the P2-P1 position and its binding resembled the conformation as the natural substrate binding. The P2 threonine residue of VP1 forms water-mediated hydrogen bonds with Gln95 and Ser125. The amide moiety of the fragment displaces the water molecule and forms direct hydrogen bonds. (C) Fragment elaboration towards P3 (left) and P1’(right). (D) Two distinct modes of fragment recognition involving Tyr89: displacement of Tyr89 from the binding cleft (left) and stabilization of Tyr89 within the binding cleft (right). (E) Two Z32279730-derived compounds displace the natural substrate from the active site of the 2A precursor. PanDDA event map shown as orange mesh.

Beyond the P2-P1 anchoring region, substrate-referenced fragment mapping revealed opportunities for fragment elaboration towards adjacent subsites. For example, the aromatic ring of fragment NCL-00024665 in **x1019** (PDB ID:7H4O) occupies the P1 position, while its carboxyl moiety extends towards to P1’ position, overlapping with the scissile bond region of the natural substrate (Figure 3C, right). The carboxyl group interacts with side chain of His21, while its methoxy group forms a weak hydrogen bond with catalytic residue Cys110. On the other hand, fragment Z99601600 in **x0732** (PDB ID:7H4D) retains its phenyl ring occupying at the P1 position, while its amide group extends towards the P3 position, spatially overlapping with the backbone of the P3 threonine, suggesting a potential growth vector towards the channel spanning the P3-P4 region. Together, these fragment poses highlight opportunities for fragment elaboration from the P2-P1 anchoring position.

The orthosteric fragment-binding poses also revealed two distinct modes of fragment recognition involving Tyr89, specifically Tyr89-displaced and Tyr89-stabilized conformations (Figure 3D). While most fragment occupying the P2-P1 region displace the side chain of Tyr89 to the open state resembling that observed in the precursor structure, as exemplified by **x0884** (PDB ID:7H4K) (Figure 3D, left), a few fragments directly interact with Tyr89 and retain this bulky side chain within the binding cleft. This alternative binding mode, exemplified by **x0446** (PDB ID:7H3N) (Figure 3D, right), suggests that stabilization of Tyr89 in its partially closed conformation may offer an alternative strategy for orthosteric inhibitor development.

The P2-P1 region as an anchoring site was further supported by structural evidence of substrate displacement by small molecules. Two Z32279730-derived follow-up compounds ASAP-0032594 and ASAP-0036645, developed from our fragment-to-lead work^17^, were observed to displace the natural substrate from the active site upon soaking into 2A precursor crystals (Figure 3E). Both compounds occupy only the P2-P1 region and exhibit low-to-moderate micromolar IC50 values against mature 2A protease^17^. Importantly, the displacement of the natural substrate from the active site also provides a structural rational for targeting intramolecular VP1-2A cleavage.

### The cryptic pocket emerges through Loop1 rearrangement and side-chain reorientation of His71 and Arg115

Integration of the fragment hits from the precursor and mature 2A screens revealed that the cryptic pocket emerges from two key conformational features. Fragments bound to the 2A precursor highlight the role of Loop1 mobility in exposing the pocket for fragment binding (Figure 4A, D), whereas fragments bound to mature 2A reveal an inducible channel gated by the side chains of His71 and Arg115, further expanding the accessible binding region (Figure 4B).

**Figure 4.**
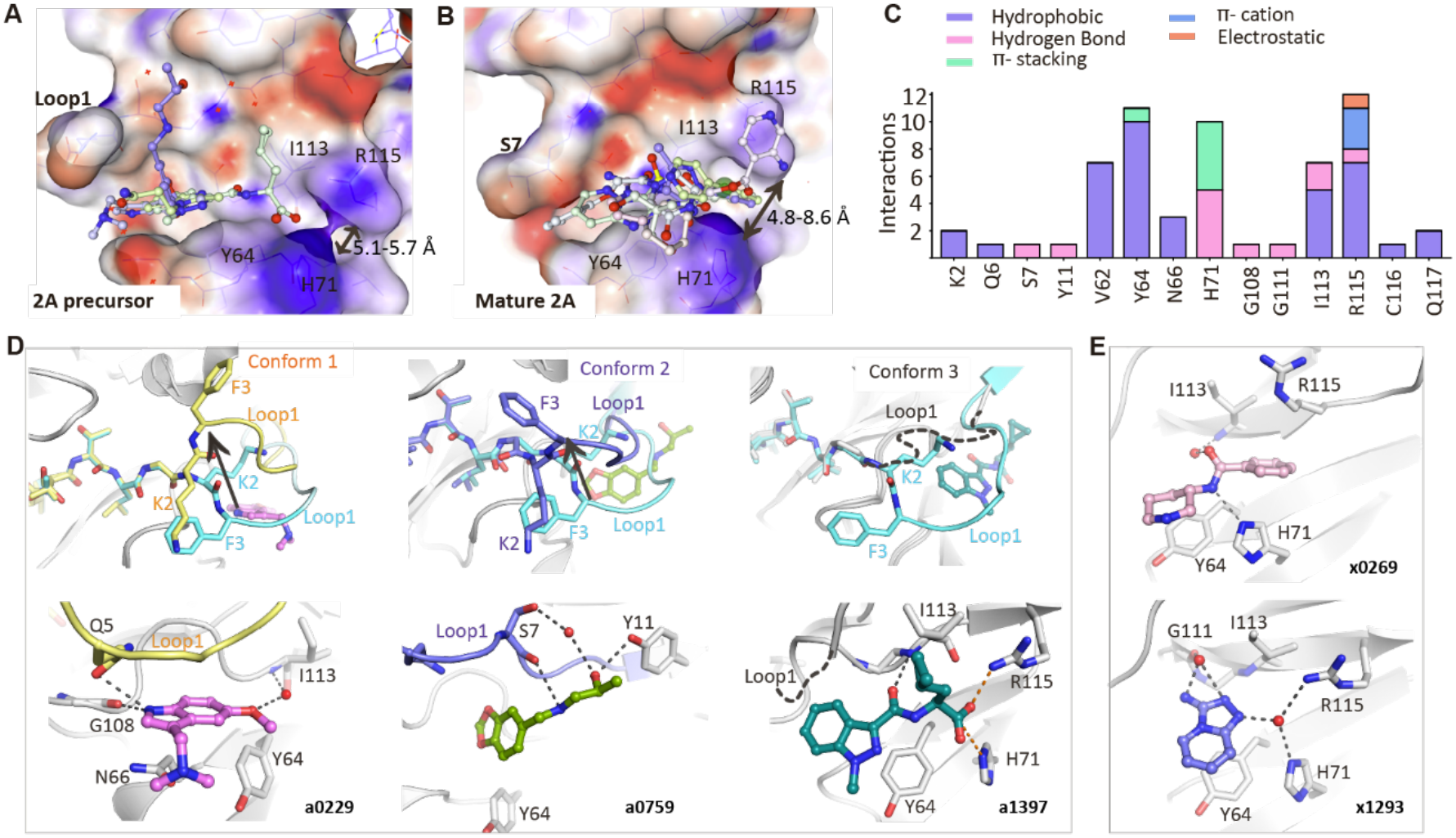
The cryptic pocket is formed by conformational rearrangements of Loop1 and side chains of His71 and Arg115. (A) Fragment binders cluster within a cryptic pocket in the 2A precursor. (B) Fragment hits observed in the mature 2A protease occupy the same region as (A). In the mature 2A protease, a side-chain rearrangement of Arg115 opens an extended channel. (C) Analysis of fragment-protein interactions highlights the key interacting residues Tyr64, His71 and Arg115, hereafter named as interacting motif Y64-H71-R115. (D) Diverse conformations of Loop1 are observed in fragment-bound precursor structures **a0229** (left, fragment ID: Z1509140850), **a0759** (middle, fragment ID: Z1889787519) and **a1397** (right, fragment ID: Z2035180356). Detailed fragment-protein interactions were shown in the bottom. (E) Representative fragments observed from mature 2A form interactions with Tyr64, His71 and Arg115. Top: fragment Z1456069604, bottom: Z362020366.

The structural plasticity of Loop1 is represented by its diverse conformations observed in the fragment-bound 2A precursor structures (Figure 4D). In structure **a0229**, Loop1 is flipped upwards approximately 8 Å relative to the apo state, while the N-terminal VP1 residues ‘ITTL’ are well aligned to its apo state (Figure 4D, left). Similarly, **a0759** reveals a backbone rearrangement of Loop1 that opens a continuous binding channel, while VP1 residues are structurally conserved (Figure 4D, middle). In contrast, although fragments in **a1397** and **a0503** occupy the same region, Loop1 is disordered in the corresponding structures (Figure 4D, right, Supplementary Figure 1B).

The distinct Loop1 conformations are likely influenced by interactions formed upon fragment binding. In structure **a0229**, the indole ring of the bound fragment is sandwiched between backbone of Loop1 and the side chain of Asn66. The indole forms a 2.8 Å hydrogen bond with the backbone of Gly108 (Figure 4D, left), with no other direct interactions observed. The benzodioxole-based fragment in **a0759** (Figure 4D, middle) contains an amine motif that forms a hydrogen bond with the backbone of Ser7 in Loop1, and its hydroxyl group forms a water-mediated H-bond with the side chain of Ser7, and an H-bond with the side chain of Tyr11. Fragment Z2035180356 in **a1397** adopts a distinct binding mode, with its indazole ring forming a stacking interaction with Tyr64 and its carboxylate group engaging His71 and Arg115 through electrostatic interactions (Figure 4D, right). The amide linker further forms a hydrogen bond with the backbone of Ile113. Loop1 is disordered in **a1397** and **a0503** likely due to no direct interactions formed between Loop1 and fragments.

### Conserved interaction motif Y64-H71-R115 suggests the ligandability of the cryptic pocket

Fragments bound to the mature 2A mainly occupy the extended channel region gated by His71 and Arg115. Among the 12 fragments, 4 fragments contain an aromatic ring positioned between the side chains of His71 and Arg115, expanding the channel to approximately 8.6 Å in width (Figure 4B), as exemplified by **x0269** (PDB ID: 7H32) (Figure 4E). The amide group of Z1456069604 in **x0269** further forms a hydrogen bond with His71. In contrast, fragment Z362020366 (PDB ID: 7H55) in **x1293** forms a π-stacking interaction with side chain of Tyr64 and water-mediated hydrogen bonds with side chains of His71 and Arg115. Two additional water-mediated H-bonds are formed with the backbone of Gly111(Figure 4E).

Analysis of the combined fragment-protein interactions of both immature and mature 2A states identified Tyr64, His71 and Arg115 as recurrent interacting residues within the cryptic pocket, hereafter referred as Y64-H71-R115 interaction motif. Among the 12 fragment hits, 9 interact with Tyr64 through pi-stacking and hydrophobic interactions, while 5 and 9 fragments interact with His71 and Arg115, respectively, through hydrophobic interactions, hydrogen bonding or electrostatic interactions (Figure 4C). Hydrophobic interactions with Val62 and Ile113 are also frequently observed, providing additional anchoring interactions. Together, these recurring interaction patterns suggest the Y64-H71-R115 motif as a key recognition element and support the ligandability of the cryptic pocket.

### Molecular dynamics simulations reveal the conformational stability and accessibility of the cryptic pocket

Motivated by the observation of conformational variability of Loop1 and the His71-Arg115-gated channel, we used molecular dynamics (MD) simulations to investigate their conformational dynamics and assess the stability and accessibility of the cryptic pocket (Figure 5). Two fragment-bound 2A precursor structures (**a0229** and **a0759**), were selected to represent distinct initial conformations of Loop1 for simulations. For each structure, paired simulations were performed with the fragment retained or removed to assess the influence of ligand occupancy on local conformational dynamics. Three pairs of inter-residue distances were measured to monitor the Loop1 mobility: the distances between structurally conserved catalytic residue His21 and Loop1 residues Gly1, Gly4, and Ser7 (Figure 5A). In parallel, 2A precursor structure **a1397** and mature 2A structure **x0269** were selected to study the opening of the His71-Arg115-gated channel by monitoring the distance between the geometric centroid of the His71 imidazole ring and the side chain of Arg115 (Figure 5B).

**Figure 5.**
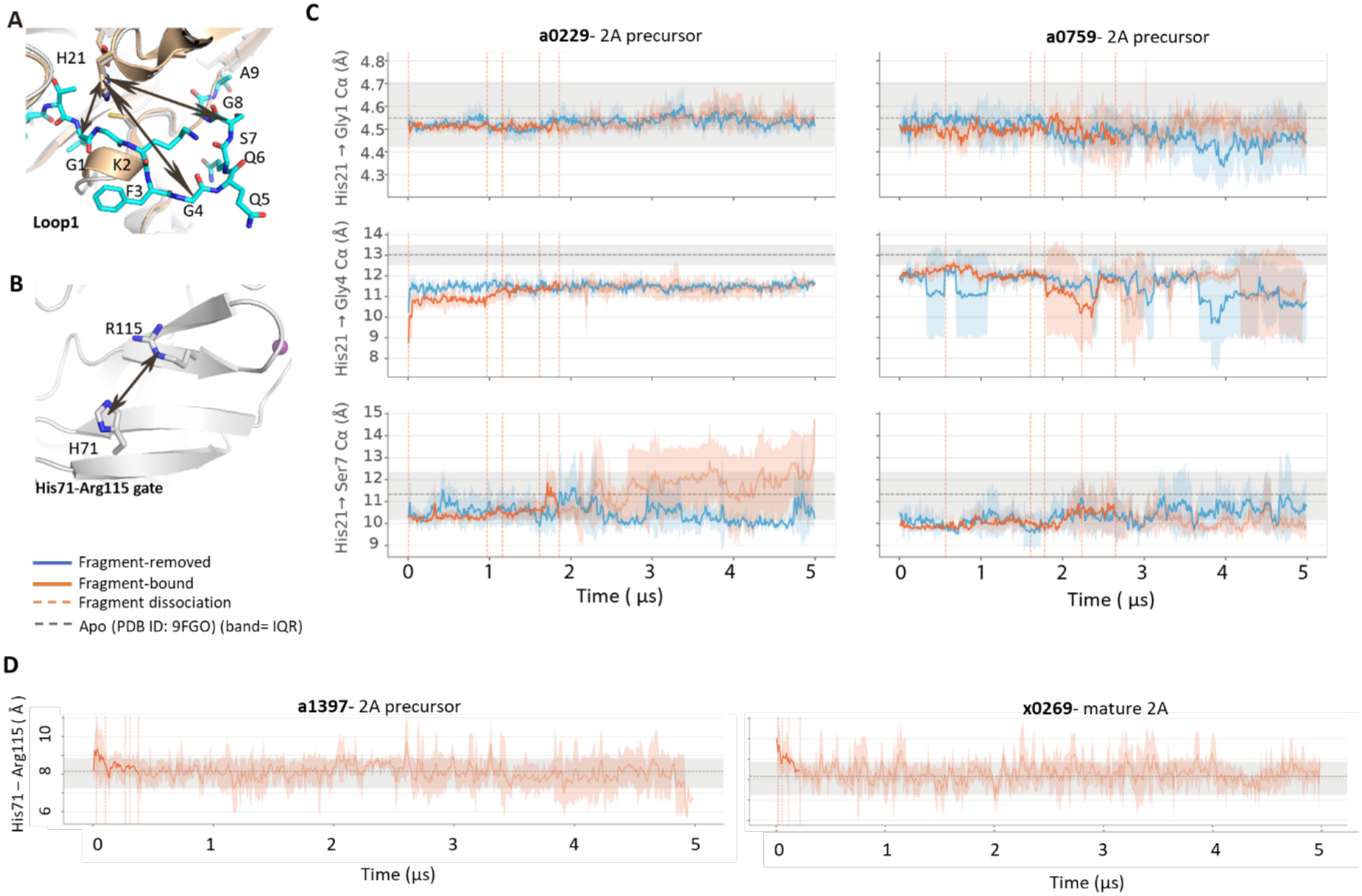
Molecular dynamics simulations reveal the conformational behaviours of Loop1 and His71-Arg115-gated channel. (A) Three pairs of inter-residue distances were selected to monitor the Loop1 mobility in the 2A precursor. Distances were measured between the centroid of the His71 imidazole ring and the backbone Cα atom of Gly1, Gly4 and Ser7 within Loop1. (B) Distance between the geometric centroid of the His71 imidazole ring and the side chain of Arg115 is selected to monitor the opening of His71-Arg115-gated channel. (C) Loop1 conformational dynamics in fragment-bound (orange line) and fragment-removed (blue line) simulations. (D) Ligand-associated expansion of the His71-Arg115-gated channel. Five replicate simulations of 5 microseconds were performed for each structure. The replicate mean is shown as solid lines with standard deviation across the quintuplicate as shaded bands. Each dashed vertical line represents one replicate’s fragment spontaneously dissociating from the pocket. After the last replicate’s fragment has dissociated, the mean line is faded.

The simulations revealed distinct conformational behaviours of Loop1 depending on the initial conformation and fragment occupancy. In the **a0229**-derived simulations, Loop1 sampled a more restricted conformational ensemble than in the reference apo structure (PDB ID: 9FGO), as indicated by narrower distributions of the His21-Gly1 and His21-Gly4 distances throughout the 5 μs simulations (Figure 5C). Both the fragment-bound and fragment-removed trajectories showed relatively stable inter-residue distances, although spontaneous fragment dissociation was observed after approximately 1 μs in the fragment-bound simulations. Similarly, the **a0759**-derived simulations exhibited reduced conformational variability compared to the reference apo structure. Although fluctuations in the His21-Gly4 distance were observed, this is likely due to local backbone rearrangements. Both the fragment-bound and fragment-removed trajectories maintained relatively stable His21-Loop1 distances during the initial 1.5 μs. Together, these observations suggest that the observed distinct Loop1 conformations induced by backbone flip can persist over microsecond timescales.

We next examined the conformational dynamics of the His71-Arg115-gated channel. The **a1397** simulations sampled His71-Arg115 distances with median values reaching approximately 9 Å, whereas the **x0269** simulations reached up to approximately 10 Å (Figure 5D). This observation is consistent with the observed binding mode in **x0269** (Figure 4E), in which its aromatic ring is sandwiched between the side chains of His71 and Arg115, favouring an expanded channel conformation. Notably, both fragments occupying this channel dissociated within 500 ns, substantially earlier than fragments engaging with Loop1. By comparison, the reference apo structure (PDB ID: 9FGO) exhibited a median His71-Arg115 separation of approximately 8 Å. These observations suggest that ligand binding may favour an expanded conformation of the His71-Arg115-gated channel, potentially increasing the cryptic pocket’s accessibility to small molecules.

Collectively, these MD simulations reveal a conformationally adaptable cryptic pocket, with relatively persistent Loop1 conformations and a dynamic His71-Arg115-gated channel whose opening is influenced by ligand binding. These observations support the accessibility of the cryptic pocket and highlight opportunities for fragment growth.

### The cryptic pocket shows potential allosteric coupling to 2A protease activity

Accompanied by dramatic conformational changes of Loop1, a backbone reorientation at the VP1-2A cleavage site was observed in fragment-bound precursor structure **a0759**. The scissile carbonyl oxygen is reoriented approximately 43° compared to the apo state (Figure 6B), resulting a 2.7 Å hydrogen bond with the backbone of Gly108 and a weaker 3.5 Å hydrogen bond with the backbone of Cys110 (Figure 6C, right). In contrast, this carbonyl oxygen in the apo structure forms only one hydrogen bond with Gly108 at 2.9 Å, and is 5.2 Å from the backbone amide of Cys110 (Figure 6C, left). Such fragment-induced conformational change brings the scissile carbonyl oxygen into closer proximity to both Gly108 and Cys110. Since the backbone amide groups of Gly108 and Cys110 contribute to the oxyanion hole that stabilizes the tetrahedral intermediate during proteolysis, the altered scissile carbonyl oxygen geometry and its associated hydrogen-bonding network may therefore stabilize an alternative ground state conformation before self-cleavage, potentially influencing the catalytic process.

**Figure 6.**
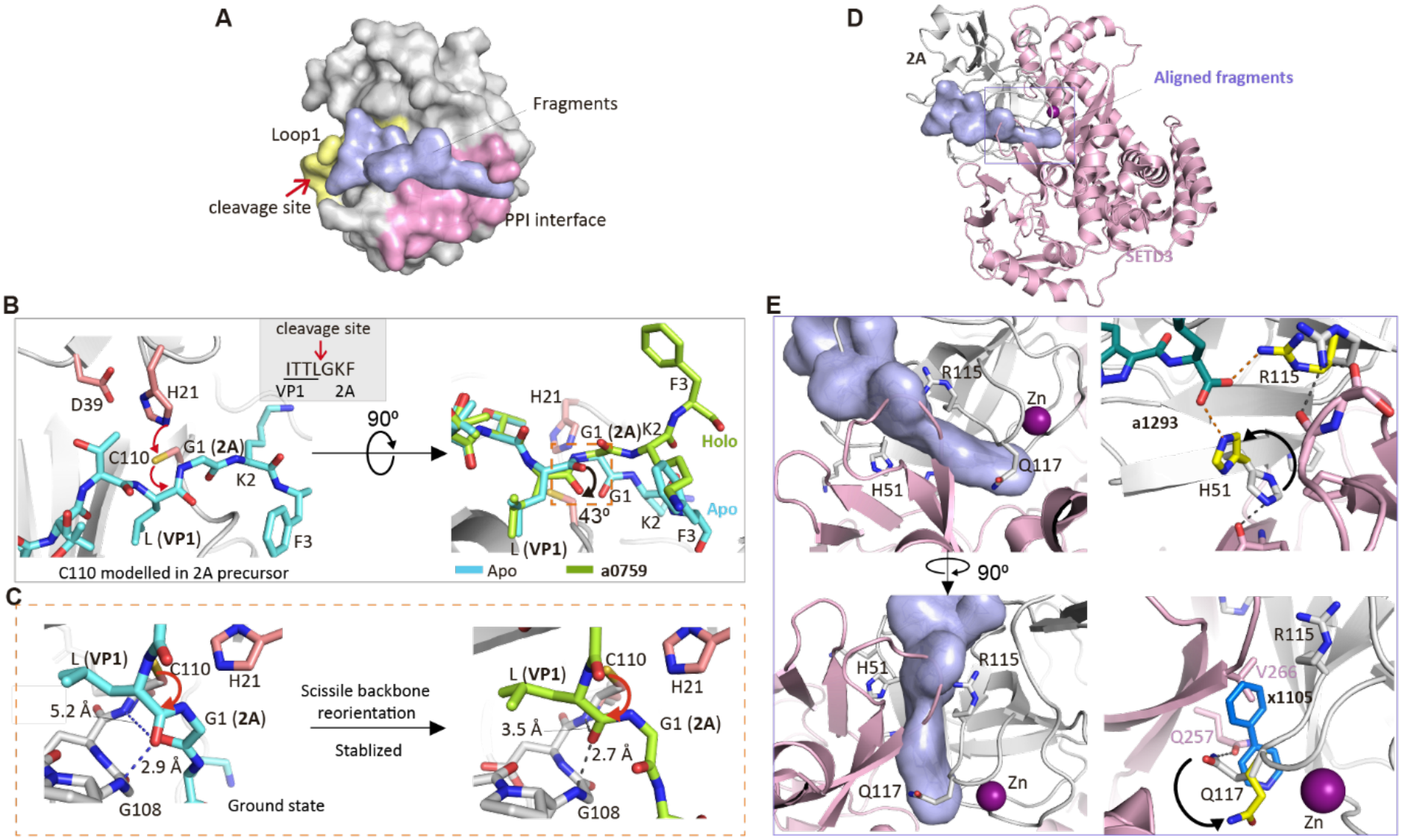
The cryptic pocket shows potential allosteric modulation of enzymatic activity and 2A-SETD3 interaction. (A) Surface view of fragments mapped on the cryptic pocket. Loop1 is coloured in cyan and the SETD3 binding interface is coloured in pink. (B) Ligand-induced reorientation of the scissile backbone carbonyl oxygen. Comparison of Loop 1 conformations between the fragment-bound and apo states revealed a ∼43° reorientation of the backbone carbonyl oxygen at the cleavage site. (C) Fragment-bound conformation change in **a0759** brings the scissile carbonyl oxygen into closer proximity to both Gly108 and Cys110. (D) Screened fragments aligned to the 2A-SETD3 complex structure. PDB ID: 8X8Q. The cryptic pocket overlaps with SETD3 binding interface. (E) Fragments binding to the cryptic pocket are structurally incompatible with SETD3 binding. Representative fragments in **a1397** and **x1105** show that fragment binding re-orients the side chains of His71, Arg115 and Gln117 that are involved in SETD3 interaction.

### Ligand binding to the cryptic pocket is structurally incompatible with SETD3 binding

In addition to the potential allosteric coupling to the active site, the cryptic pocket partially overlaps with the binding interface of the host factor SETD3 (Figure 6D, E). Structural superposition of our fragment-bound 2A structures with the 2A-SETD3 complex (PDB ID: 8X8Q) showed that fragment binding reorients the side chains of several key interacting residues for SETD3 recognition (Figure 6E). For example, fragment in **a1397** forms electrostatic interactions with His71 and Arg115, both of which contribute to SETD3 interaction through direct hydrogen bonding. The side chain of His71 adopts an approximately 70°-rotated orientation in **a1397** compared to the 2A-SETD3 complex. Similarly, fragment in **x1105** occupies a region overlapping the SETD3-binding interface (Figure 6E). The interacting residue Gln117 is also oriented away from the 2A-SETD3 interface. These observations strongly suggest that ligand binding to the cryptic pocket can potentially disrupt the 2A-SETD3 interaction by altering the conformations of key residues as well as occluding the binding interface. Together with the observed conformational coupling to the active site, these findings highlight the cryptic pocket as a potential dual-function targeting site for modulating 2A enzymatic activity and host-factor interactions.

## Discussion

Despite its multifunctional roles in enterovirus replication and host modulation, 2A protease remains relatively underexplored as an antiviral drug target. Current targeting strategies have focused predominantly on the active site, with reported inhibitors largely limited to substrate-based designs and repurposed compounds. Here, we structurally characterized the 2A protease in two distinct states, before and after its intramolecular cleavage, and mapped its targetable landscape by crystallographic fragment screening. By identifying an anchoring site for orthosteric inhibitor development and a previously unrecognized cryptic pocket, our work expands the targeting opportunities for 2A protease in antiviral drug discovery.

Structural comparison of immature and mature 2A reveals conformational plasticity within the active site that may be necessary for intramolecular VP1-2A cleavage. This is supported by the observation of structural incompatibility between the Pro107 backbone in mature state and the VP1 substrate in precursor structure, suggesting that local backbone rearrangements accompany intramolecular cleavage processing. Although the potential influence of Cys110Ala mutation on the observed conformational differences cannot be excluded, the precursor-like backbone conformation of Pro107 was also observed in several fragment-bound mature active 2A structures, suggesting that the backbone flip may be associated with ligand occupancy at the cleavage site. Beyond the previously characterized conformational plasticity of the ligand-recognition bII2-cII loop and its role in regulating the binding cleft accessibility^15, 18^, our observations further reveal how an alternative conformation of Tyr89 is stabilized within the binding cleft through a Cys110-centred hydrogen-bonding network. This observation also indicates that Cys110 may function not only as the catalytic nucleophile but also as a structural element contributing local conformational rearrangements within the active site.

Substrate-referenced fragment mapping reveals orthosteric targeting opportunities beyond conventional substrate mimicry. The P2-P1 region emerges as a key anchoring position for inhibitor design, while comparison of fragment-binding poses with natural substrate-binding mode informs potential growth vectors towards adjacent subsites. Perhaps more importantly, the displacement of the natural substrate by fragment-derived compounds indicates that small molecules can compete with the covalently linked natural substrate for active site occupancy. The inhibition of 2A self-cleavage has further been experimentally demonstrated in our fragment-to-lead work^17^, supporting the feasibility of targeting the intramolecular cleavage through orthosteric inhibition, with the potential to achieve substoichiometric inhibition of viral replication as demonstrated for the HIV-1 capsid inhibitor lenacapavir^13^.

Comparative analysis of the two crystallographic fragment screens identified a cryptic pocket bridging the orthosteric site and the conserved Zn-binding site. Its location, together with the associated conformational changes, raises the possibility that this cryptic pocket could be exploited to modulate both the enzymatic activity of 2A and its interactions with host protein SETD3, required for RNA replication of enteroviruses^19^. Such dual functional connectivity provides an alternative targeting opportunity and may offer a route to modulate multiple functions of 2A through a single binding site. However, whether a compound that occupied this cryptic pocket would exert allosteric effects on protease activity, or vice versa, remains to be experimentally demonstrated. The fragment binders identified here provide chemical starting points for structure-guided follow-up designs. Subsequent biochemical, genetic and biophysical studies will determine whether targeting this pocket can effectively modulate the multiple functions of 2A during the viral infection cycle.

In summary, our findings expand the targetable landscape of EV-A71 2A protease beyond the conventional active site. Structural characterization of 2A before and after self-cleavage, combined with crystallographic fragment screening, has revealed distinct ligandable sites that could be exploited for inhibitor development. In particular, the identification of a cryptic pocket that associated with both enzymatic activity and binding of a critical host factor has provided an alternative site for targeting multiple functions of 2A. Together, our findings provide a structural basis for both orthosteric inhibitor development and alternative strategies that exploit the conformational dynamics of 2A for antiviral discovery.

## Methods

### Protein expression, purification and crystallization

Plasmid encoding EV-A71 2A precursor protein was transformed into Rosetta (DE3) cells and expressed in TB media with autoinduction additives (Formedium AIMTB0210) by adding 0.2mM IPTG, incubating at 18°C for 20 hours. Cell pellet was resuspended in base buffer (10mM HEPES pH 7.5, 500 mM NaCl, 5% glycerol, 0.5 mM TCEP with benzonase (0.01 mg/mL) and lysozyme (0.2 mg/mL). Cells were lysed by sonication and clarified by centrifugation at 38,000 x g at 4°C for 1 hour. The clarified lysate was passed through nickel resin in a gravity flow column (Glass Econo-column, 7372522, Bio-Rad). The resin was washed with wash buffer (base buffer + 30mM imidazole), then eluted sample with elution buffer (base buffer + 500mM imidazole). Elutions were desalted into base buffer using Cytiva HiPrep 26/10 Desalting Column as per manufacturer’s instruction. Desalted sample was incubated with SUMOstar protease (LifeSensors) protease at mass ratio of 1:5 at 4°C overnight to remove the SUMO tag. On the following day, sample was poured over the nickel resin to remove protease and uncleaved protein. The flow-through was collected and concentrated prior to size exclusion chromatography. The gel filtration buffer contains 25mM HEPES pH7.5, 150 mM NaCl, 2.5% glycerol, 0.5mM TCEP.

The purified 2A precursor protein was concentrated to ∼15 mg/ml for crystallization. Crystallization was performed using the sitting-drop vapor diffusion method at 20 °C. The crystals were obtained in the condition containing 1.8M NaCl and 15% ethanol within 48 hours.

### Crystallographic fragment screening, data collection and analysis

The crystallographic fragment screen was performed using the XChem facility at Diamond Light Source, UK. Fragments from DSi-Poised Library^20^, MiniFrags Probing Library^21^, Covalent MiniFrags^22^, and SpotXplorer^23^ were dispensed into crystal drops by ECHO Liquid Handler with 20% (v/v) DMSO in the final condition and incubated for two hours at 20 °C.

Diffraction data were collected at the I04-1 beamline at Diamond Light Source at 100 K. The X-ray diffraction data was processed using combined software, including XDS^24^, autoPROC^25^, Xia2^26^ and DIALS^27^. The downstream analysis was performed using XChemExplorer^28^. Ligand restraints were generated with ACEDRG^29^ and GRADE^30^. PanDDA2 was performed for fragment hit identification. Electron density map was generated by Dimple^31^. Model building and refinement were carried out in COOT^32^ and Refmac^33^ via the XChemExplorer platform.

### Molecular dynamics simulations

The structures were prepared using OpenEye SPRUCE and PDBFixer 1.12. Zn, DMSO, ethyl glycerol and Cl were removed from the structures. For fragment-bound structure **x1397**, the residues 2-7 gap was rebuilt by adding Lys2, Phe3, Gly4, Gln5, Gln6, Ser7 using PDBFixer. Every bound ligand is the crystallographic fragment in its own crystal’s coordinates retained in place. Apo structures were created as complexes with ethane, which drifted freely through the simulation box and was verified not to stably interact with any location on the protein. Systems were parameterised with Amber FF14SB, OpenFF 2.2.0 (Sage) for the ligands and TIP3P waters in a cubic 12A solvent box. Only neutralising counterions were added (NA^+^ and Cl^−^). As a simulation engine, OpenMM 8.2^34^ was used with PME, a nonbonded cutoff of 1.0 nm and HMR. Temperature was set to 300K and a timestep of 4fs was used. Default minimization was run with subsequent equilibration of 5000 steps. The NPT production ensemble was run with a reporting interval of 5ps per frame. Production simulations were run for 5000 ns; each system was simulated in quintuplicate with different random seeds. All simulations ran on MSKCC’s HPC with a mix of A40, L40S, A100, H100 and H200 cards. Data analyses were done using a combination of MDAnalysis 2.10.0^35^ and RDKit 2025.09.5.

## Data Availability

Crystallographic coordinate and structure factor for the 2A precursor crystal structure has been deposited in the PDB with the accession codes 9FGO.

Fragment-bound 2A precursor structures are released in Fragalysis: https://fragalysis.diamond.ac.uk/viewer/react/preview/target/A71EV2AZ/tas/lb32627-352

## Acknowledgements

Research reported in this publication was supported by NIAID of the National Institute of Health under award number U19AI171399. The content is solely the responsibility of the authors and does not necessarily represent the official views of the National Institute of Health. Authors acknowledge Diamond Light Source for access to the I04-1 beamline and XChem facilities through proposal lb32627.

---

**Supplementary Table 1.**
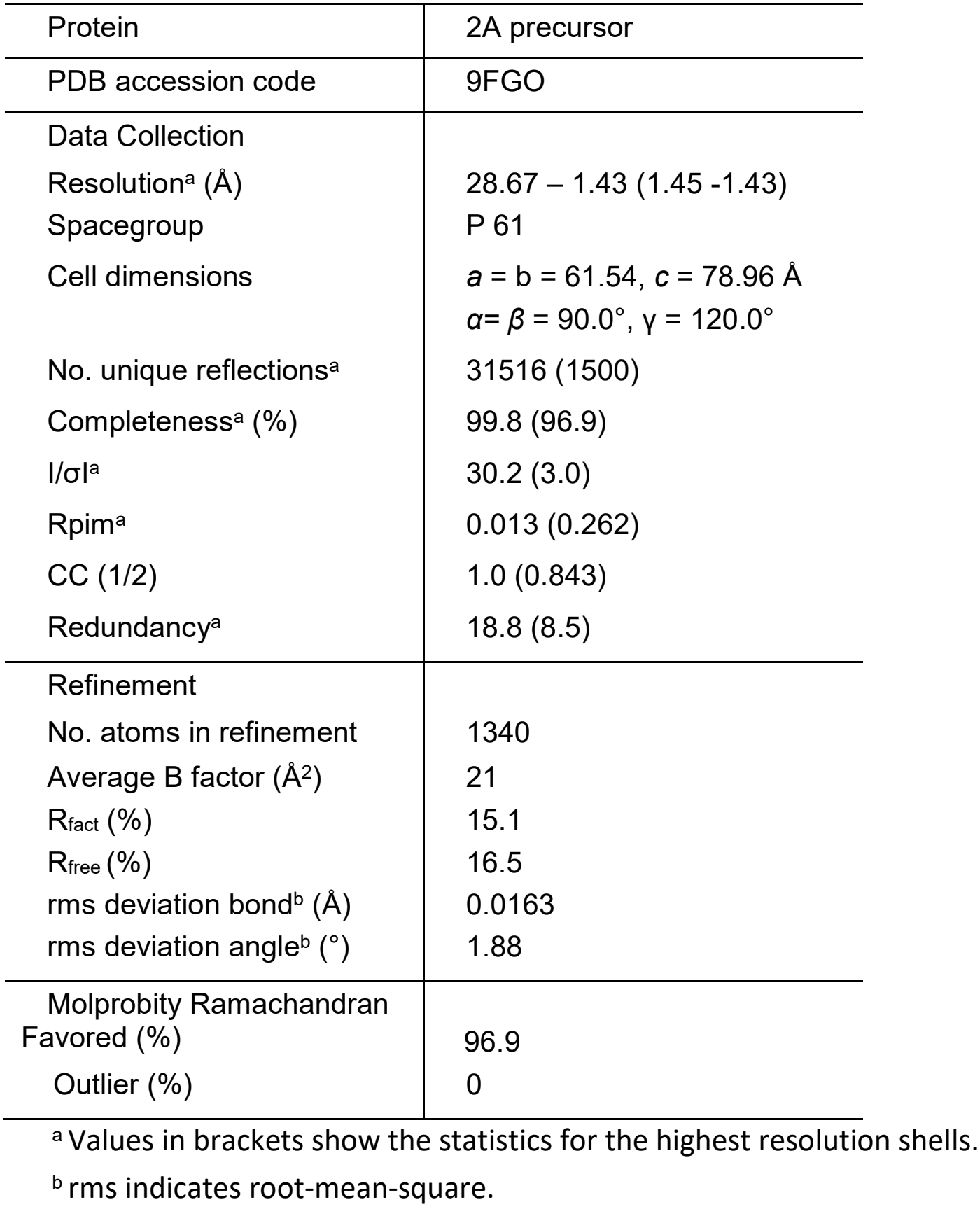
Data collection and refinement statistics.

| Protein | 2A precursor |
|---|---|
| PDB accession code | 9FGO |
| Data Collection |  |
| Resolution<sup>a</sup> (Å) | 28.67 – 1.43 (1.45 -1.43) |
| Spacegroup | P 61 |
| Cell dimensions | *a* = b = 61.54, *c* = 78.96 Å<br>*α*= *β* = 90.0°, γ = 120.0° |
| No. unique reflections<sup>a</sup> | 31516 (1500) |
| Completeness<sup>a</sup> (%) | 99.8 (96.9) |
| I/σI<sup>a</sup> | 30.2 (3.0) |
| Rpim<sup>a</sup> | 0.013 (0.262) |
| CC (1/2) | 1.0 (0.843) |
| Redundancy<sup>a</sup> | 18.8 (8.5) |
| Refinement |  |
| No. atoms in refinement | 1340 |
| Average B factor (Å<sup>2</sup>) | 21 |
| R<sub>fact</sub> (%) | 15.1 |
| R<sub>free</sub> (%) | 16.5 |
| rms deviation bond<sup>b</sup> (Å) | 0.0163 |
| rms deviation angle<sup>b</sup> (°) | 1.88 |
| Molprobity Ramachandran Favored (%) | 96.9 |
| Outlier (%) | 0 |

<sup>a</sup> Values in brackets show the statistics for the highest resolution shells.
<sup>b</sup> rms indicates root-mean-square.

**Supplementary Figure 1.**
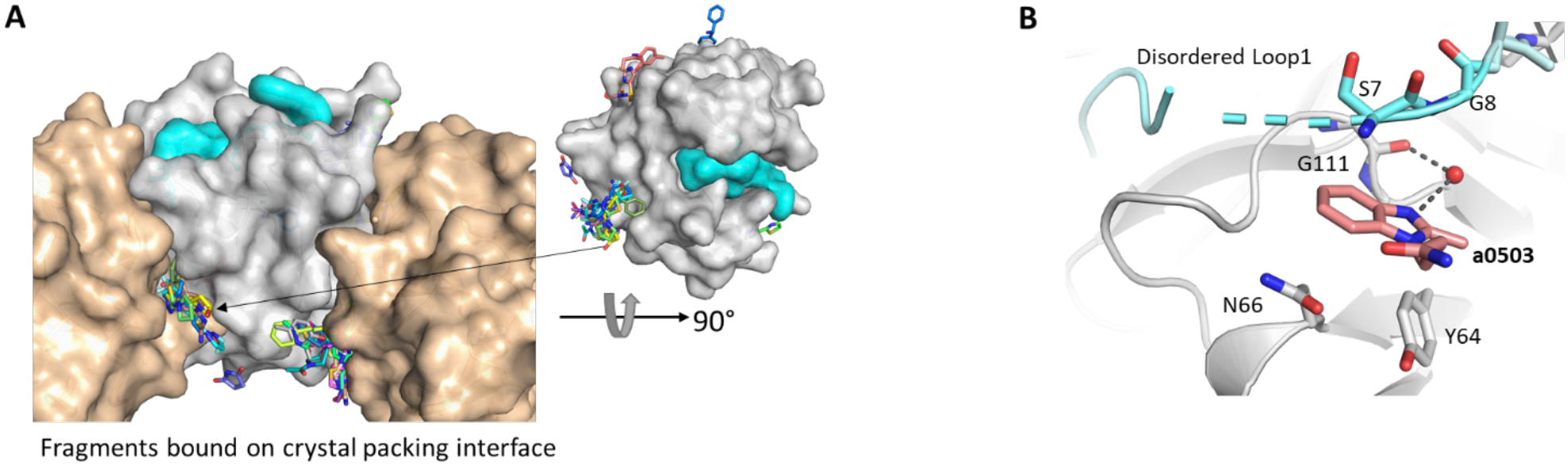
(A) Most fragment binders observed in the 2A precursor were attached to the protein-protein interface induced by crystal packing. (B) Loop1 in fragment Z53116498 bound-structure **a0503** is disordered.

